# Autoregressive Generation of Dendritic Morphologies with a Transformer

**DOI:** 10.64898/2026.12.02.770362

**Authors:** Ibuki Sugimura, Taira Kobayashi

## Abstract

Neurons exhibit diverse morphologies, which have been suggested to contribute to their computational capabilities. A computational approach using diverse neuronal morphology data would provide an efficient and effective method to evaluate this hypothesis. We propose a method to generate diverse, realistic neuronal morphologies for this purpose. Our approach uses a Transformer-based generative model that learns the entire dendritic structure, including node positions, branching structure, and branch curvature. The model represents each neuron as a sequence of nodes in depth-first order, each described by its type (terminal, continuation, or bifurcation) and position, and generates the sequence autoregressively, one node at a time. Using the same model configuration, we trained the model separately on three datasets that differed in species and cell type. In all three cases, the generated neurons reflected the characteristics of the real neurons. For most of the nine morphometrics, including the number of branch points and total length, the distributions were similar to those of real neurons, although some branch angle metrics were not reproduced. These results suggest that models with the same configuration can learn the type-specific morphological features of each dataset, providing a basis for generating diverse neuronal morphologies to evaluate the role of morphological diversity in neuronal computations.

## 1. Introduction

The dendrites of neurons spread out in space like trees, and their morphologies are diverse. By processing the signals that propagate along its dendrites, even a single neuron can compute linearly inseparable functions, such as exclusive OR (Gidon et al., 2020). Thus, neuronal morphology may enable a single neuron to perform various logical operations on input signals and distinguish temporal patterns. Furthermore, differences in neuronal morphology may contribute to the diversity of such computational capabilities (Nedelescu et al., 2018). While simulation studies are effective for examining the relationship between neuronal morphology and computational capability, such studies require realistic and diverse morphological data for neurons.

To address this challenge, several studies have sought methods to augment the available data by generating realistic morphologies. Existing approaches can be broadly classified into rule-based methods (Torben-Nielsen and De Schutter, 2014; Kanari et al., 2022), which algorithmically mimic neuronal growth, and learning-based methods (Yang et al., 2024; Zhu et al., 2025), which capture the distribution of real morphologies using machine learning. Rule-based methods add nodes to the tips of existing branches, determining the type (terminal, continuation, or bifurcation) and position of each new node according to predefined rules. As a result, they can generate the entire dendritic structure including the nodes and the edges connecting them. However, because essential features that determine neuronal morphology remain unclear, these methods may fail to generate realistic morphologies. For example, they tend to generate neurons with more branch points than real ones. In contrast, learning-based methods learn directly from real morphologies and can therefore capture such features without specifying them in advance. Most of these methods learn only node positions. The edges are either taken from reference neurons in the training data (Yang et al., 2024) or inferred after node generation (Zhu et al., 2025). Hence, these methods have difficulty generating branching structures that reflect those of real neurons.

In this study, we propose a learning-based method that learns the entire dendritic structure, including both nodes and edges. We represent each neuron as a sequence of nodes in depth-first (DF) order, in which the parent of each node, and hence its edge, is uniquely determined by the types (terminal, continuation, or bifurcation) of the preceding nodes. Thus, the model learns the entire structure from the distribution of the type and position of the next node given the preceding nodes. To learn this distribution, the model must identify the connections between nodes based on their DF indices, because parent and child nodes that are physically close can sometimes be far apart in the DF order. The proposed model learns this distribution using a Transformer (Vaswani et al., 2017), which can attend to any preceding node regardless of its distance in the sequence and learns which nodes to attend to.

## 2. Materials and methods

### 2.1 Data Representation

We constructed training data for the proposed model from neuronal morphologies described in the SWC format (Cannon et al., 1998). In this format, a neuron is represented as a tree rooted at the soma, in which every other node has exactly one parent. Each node has seven attributes: node ID *i*, structure flag t_*i*_ (soma, axon, dendrite, etc.), spatial coordinates ***x***_*i*_ = (*x*_*i*_, *y*_*i*_, *z*_*i*_), radius *r*_*i*_, and parent ID P_*i*_.

The nodes of each neuron were arranged in depth-first (DF) order. Starting at the root, we obtain DF order by repeatedly moving to the next unvisited child of the most recently visited node that still has unvisited children. Consequently, all descendants of a node are visited before its next sibling. A parent therefore always precedes its children, and the subtree rooted at any node occupies a contiguous segment of the sequence. In particular, a terminal node is followed by the next child of the most recently visited branch point that still has unvisited children, or by the next child of the root if no such branch point exists.

After renumbering the node IDs in DF order, we computed a triplet *v*_*i*_ = (ΔID_*i*_, Δ***xyz***_*i*_, C_*i*_) for each node *i* and used the resulting sequence as the model input:

1. ID difference from the parent, ΔID_*i*_ = *i* − P_*i*_ (0 for the soma). ΔID_*i*_ = 1 indicates that the parent is the immediately preceding node; larger values indicate how far back in the sequence the parent lies.
2. Coordinates relative to the parent, Δ***xyz***_*i*_ = ***x***_*i*_ − ***x***_P*i*_ (**0** for the soma).
3. Number of children, C_*i*_ ∈ {0, 1, 2 }, corresponding to terminal, continuation, and bifurcation nodes, respectively (3 for the soma). The value never exceeds 2 because all multifurcations except those at the soma were converted into bifurcations during preprocessing (Section 2.4).

The tree structure and node coordinates of the original neuron can thus be reconstructed from the node sequence *V* = (*v*_1_, *v*_2_, … , *v*_*N*_), where *N* is the number of nodes. Hereafter, we refer to node *i* simply as node *v*_*i*_. Note that the structure flag t_*i*_ and radius *r*_*i*_ were neither inputs to nor outputs from the model.

### 2.2 Model

Our goal is to learn the distribution of real neuronal morphologies and to generate new morphologies from it. To this end, we factorize the joint distribution of the node sequence *V* (Section 2.1) into a product of conditional distributions:

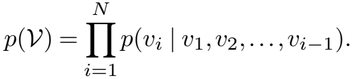

We model each conditional distribution with a network consisting of three components: an Embedding Layer, a Transformer Layer, and a Growth Head (Figure 1A). Specifically, the Embedding Layer maps the preceding nodes *v*_1_, … , *v*_*i*−1_ to embedding vectors, the Transformer Layer transforms these vectors into hidden states, and the Growth Head outputs the conditional distribution of the next node *v*_*i*_. During training, we feed the node sequences of real neurons into the model and maximize the likelihood of each node under its predicted conditional distribution (Section 2.5). During generation, we repeatedly sample *v*_*i*_ from the predicted distribution and append it to the sequence, thereby generating a neuron autoregressively, one node at a time (Section 2.6).

**Figure 1.**
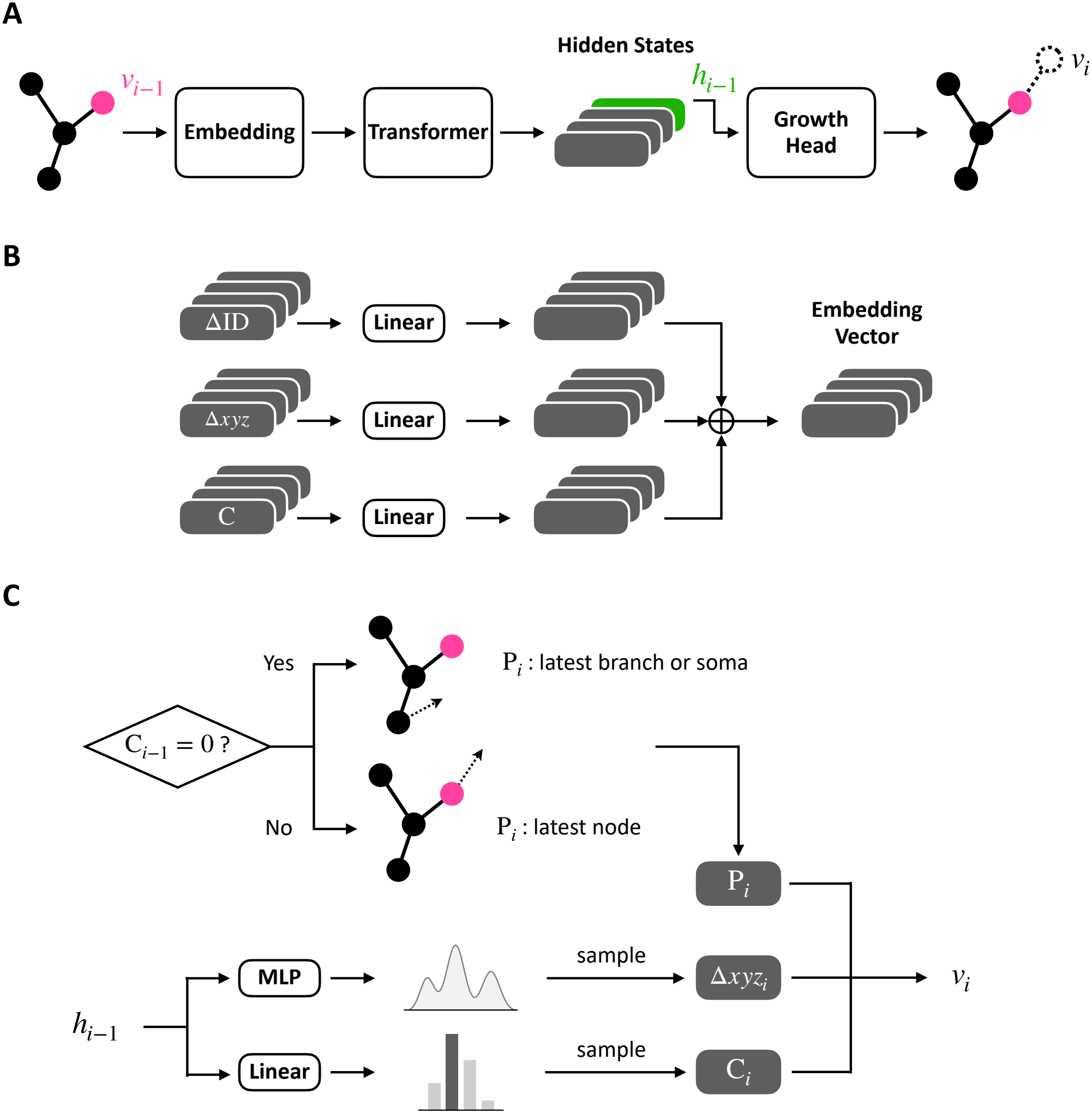
Overview of the proposed model. (A) Generation pipeline. The Transformer encodes the embeddings of the nodes generated so far, and the Growth Head appends the next node (dashed) to the tree based on the hidden state ***h***_*i*−1_. The pink node indicates the most recently generated node. (B) Embedding Layer. Each node is embedded as the sum of three features: the ID difference from its parent (ΔID), the relative coordinates to its parent (Δ***xyz***), and its number of children (C). (C) Growth Head. Top: the parent P_*i*_ of the next node is selected deterministically from the number of children C_*i*−1_ of the previous node. If the previous node is a terminal node, P_*i*_ is the latest branch point on the stack (or the soma if the stack is empty); otherwise, P_*i*_ is the previous node. Bottom: from ***h***_*i*−1_, an MLP predicts a Gaussian mixture over Δ***xyz***_*i*_, and a linear layer predicts a categorical distribution over C_*i*_ ∈ {0, 1, 2} and EOS. Both are sampled during generation.

The Embedding Layer (Figure 1B) maps each node *v*_*i*_ to an embedding vector ***e***_*i*_ ∈ℝ^*D*^ . Each of the three elements of *v*_*i*_ is projected to a *D*-dimensional vector by a separate linear layer, and ***e***_*i*_ is defined as the element-wise sum of these vectors. The preceding nodes *v*_1_, … , *v*_*i*−1_ are thus represented by the matrix ***E*** = [***e***_1_, … , ***e***_*i*−1_]^*⊤*^ ∈ ℝ^(*i*−1)*×D*^ , whose rows are their embedding vectors.

The Transformer Layer transforms ***E*** into hidden states ***H*** = [***h***_1_, … , ***h***_*i*−1_]^*⊤*^ ∈ ℝ^(*i*−1)*×D*^ . Following the decoder-only architecture of GPT-2 (Radford et al., 2019), each Transformer block consists of layer normalization, multi-head attention, a second layer normalization, and a multilayer perceptron (MLP). We used 6 blocks and 8 attention heads, with an embedding dimension of *D* = 256 and an MLP hidden dimension of 1,024. The hidden state ***h***_*i*−1_, which summarizes the nodes up to *v*_*i*−1_, is then fed into the Growth Head to obtain the conditional distribution of the next node *v*_*i*_.

The Growth Head (Figure 1C) determines the parent P_*i*_ of the next node and outputs the distributions of its relative coordinates Δ***xyz***_*i*_ and number of children C_*i*_ in three steps. First, the parent P_*i*_ is determined by the following rule during generation (during training, the ground-truth parent is used). The rule uses a stack that holds, in order of generation, the branch points (C = 2) whose second child has not yet been generated. If the previous node is a terminal node (C_*i*−1_ = 0), the branch point at the top of the stack is popped and becomes P_*i*_; if the stack is empty, the soma becomes P_*i*_. Otherwise (C_*i*−1_ ≠ 0), P_*i*_ is the previous node *v*_*i*−1_, and if C_*i*−1_ = 2, *v*_*i*−1_ is also pushed onto the stack. This rule ensures that the generated node sequence always forms a tree in DF order. Next, an MLP maps ***h***_*i*−1_ to the parameters of a Gaussian mixture over Δ***xyz***_*i*_, as in a mixture density network (Bishop, 1994). Finally, a linear layer maps ***h***_*i*−1_ to a categorical distribution over four classes: C_*i*_ = 0, 1, and 2, and an end-of-sequence (EOS) class that terminates generation. EOS can be selected only if C_*i*−1_ = 0 and the stack is empty, that is, only when P_*i*_ would be the soma. During generation, Δ***xyz***_*i*_ and C_*i*_ are sampled from their respective predicted distributions.

### 2.3 Datasets

We used three datasets to train and evaluate the model. Mouse-V1 comprises neurons from the mouse primary visual cortex (V1) in the MICrONS dataset (Bae et al., 2025). Of the 1,357 neurons (Schneider-Mizell et al., 2025), 1,119 remained after preprocessing (Section 2.4). This dataset contains two classes of neurons, excitatory (mainly pyramidal) and inhibitory (e.g., basket cells), and was used to test whether the model can learn the distribution of morphologies across multiple cell types without cell-type labels. Human-Pyr comprises 1,833 pyramidal neurons from 12 neocortical regions of healthy human subjects (Jacobs et al., 1997; Jacobs, 2001; Anderson et al., 2009), selected from the Jacobs archive (2,619 neurons) on NeuroMorpho.Org (Tecuatl et al., 2024) (RRID:SCR_002145); none were excluded during preprocessing. Mouse-MSN comprises striatal medium spiny neurons (MSNs) from healthy mice at postnatal day 56 (Park et al., 2025), selected from the Yang_XW archive (4,004 neurons) on NeuroMorpho.Org. Of the 2,466 selected neurons, 2,445 remained after preprocessing.

Each dataset was randomly split into training, validation, and test sets at a ratio of 8:1:1. The resulting numbers of neurons (*M*_train_, *M*_val_, *M*_test_) were (895, 112, 112) for Mouse-V1, (1,467, 183, 183) for Human-Pyr, and (1,957, 244, 244) for Mouse-MSN. A separate model was trained on each dataset. We refer to morphologies reconstructed from biological neurons in these datasets as Real and to those generated by the model as Generated. Within Real, we denote the test set as Real (test), the union of the training and validation sets as Real (train + val), and the entire dataset as Real (all).

### 2.4 Preprocessing

Because we modeled only dendrites, we retained only the soma and dendritic nodes of each neuron based on their structure flags. For neurons whose soma was represented by multiple nodes, soma nodes without children were then removed. Next, in order for all nodes other than the soma to form a binary tree, each multifurcation (a node with three or more children) was converted into bifurcations by shifting the attachment points of its children. Each neuron was then translated so that the soma lay at the origin, and its nodes were reordered in DF order and renumbered accordingly, with children visited in ascending order of their original IDs. Finally, neurons with fewer than 32 or more than 2,048 nodes were excluded.

### 2.5 Training Details

The loss consists of the cross-entropy loss ℒ_CE,*i*_ between the predicted categorical distribution and the ground-truth C_*i*_, and the negative log-likelihood ℒ_NLL,*i*_ of the ground-truth Δ***xyz***_*i*_ under the predicted Gaussian mixture; the latter is weighted by *w*_*i*_, and both are averaged over all nodes:

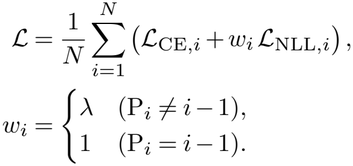

We weighted ℒ_NLL,*i*_ by *λ* for nodes whose parent is not the immediately preceding node (P_*i*_ *≠ i* −1), namely the second children of branch points and the first nodes of the second and subsequent stems from the soma. These nodes can lie far from their parents and siblings in the sequence, so generating them can require attending to distant positions. However, because they make up only a small fraction of all nodes, they contribute little to the average loss, making their positions difficult for the model to learn. We therefore set *λ* = 5.

For data augmentation, each neuron was randomly rotated in 3D about the soma. In addition, to improve robustness to error accumulation during generation, Gaussian noise was added to the spatial coordinates.

Noise was added not to all nodes of a neuron but only to a randomly selected fraction of them, which was treated as a hyperparameter.

We trained the model with Adam (Kingma and Ba, 2017) for 1,000 epochs with a batch size of 32. The learning rate was decayed from 2 × 10^−4^ to 2 × 10^−6^ following a cosine schedule. The model was implemented in PyTorch 2.11.0 (CUDA 12.8), and all experiments were run on an NVIDIA RTX PRO 6000 Blackwell GPU (96 GB VRAM).

### 2.6 Generation Details

Generation started from the soma node *v*_1_ = (0, **0**, 3), where C_1_ = 3 is reserved for the soma. The model then repeatedly sampled the next node and appended it to the sequence until EOS was selected. As in preprocessing (Section 2.4), the number of generated nodes was restricted to between 32 and 2,048. To enforce the upper limit, before sampling C_*i*_, we computed for each candidate value *c* ∈ {0, 1, 2} the sum of the number of nodes generated so far, *c*, and the number of branch points in the stack. Both *c* and the number of branch points in the stack count children that have yet to be generated, and each of these children requires at least one more node; therefore, any value of C_*i*_ for which this sum exceeds 2,048 was disallowed. This constraint ensures that every branch of the generated tree ends in a terminal node, even when generation reaches the upper limit. To enforce the lower limit, EOS was disallowed while fewer than 32 nodes had been generated.

### 2.7 Evaluation Details

To assess the morphological plausibility of the Generated neurons, we used nine morphometrics: Number of stems, Number of branch points, Number of tips, Total length, Tortuosity, Max branch order, Max branch angle, Mean branch angle, and Min branch angle. All metrics except Tortuosity follow the definitions given by Vrieler et al. (2019). Tortuosity (Otopalik et al., 2017) quantifies how much dendrites deviate from straight paths and is defined as

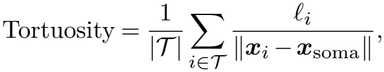

where *T* is the set of terminal nodes and *ℓ*_*i*_ is the path length from the soma to terminal node *v*_*i*_. Tortuosity is always at least 1 and approaches 1 as dendrites become straighter.

To quantify the similarity between the Real and Generated distributions of each metric, we used the first-order Wasserstein distance (WD) (Villani, 2009). For one-dimensional distributions with cumulative distribution functions *F* and *G*, the WD is given by

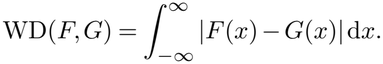

The WD is the minimum cost of transporting one distribution to the other. Smaller values indicate more similar distributions. To allow comparison across metrics, the WD for each metric was normalized by the standard deviation of that metric in Real (all).

We computed the WD for the following two cases:

1. WD_gen_: the WD between Real (test) and each of 1,000 subsets of *M*_test_ neurons drawn from the 1,000 Generated neurons for each dataset.
2. WD_real_: the WD between Real (test) and each of 1,000 subsets of *M*_test_ neurons drawn from Real (train + val).

The latter, WD_real_, serves as a baseline that quantifies the variability in WD due to sampling alone when the same number of neurons is drawn from the same population.

## 3. Results

### 3.1 Generated Neuronal Morphologies

Figure 2 shows representative Real and Generated neurons for each dataset. For all datasets, Generated neurons generally reflected the morphological features of the Real neurons. In Mouse-V1 (Figure 2, top), the model generated morphologies resembling those of the pyramidal neurons, with a single long dendrite that extends from the soma and branches at its distal end, together with dendrites spreading around the soma. It also generated morphologies resembling those of inhibitory neurons, with dendrites spreading in all directions from the soma. This suggests that the model can generate morphologies resembling both excitatory and inhibitory neurons from a mixed dataset, even without cell-type labels. In Human-Pyr (Figure 2, middle), the model generated neurons with a distinctive single straight dendrite extending from the soma, together with dendrites spreading radially on the opposite side. In Mouse-MSN (Figure 2, bottom), it generated dendrites spreading radially from the soma. In addition, the Generated neurons were comparable in size to the Real neurons in all datasets.

**Figure 2.**
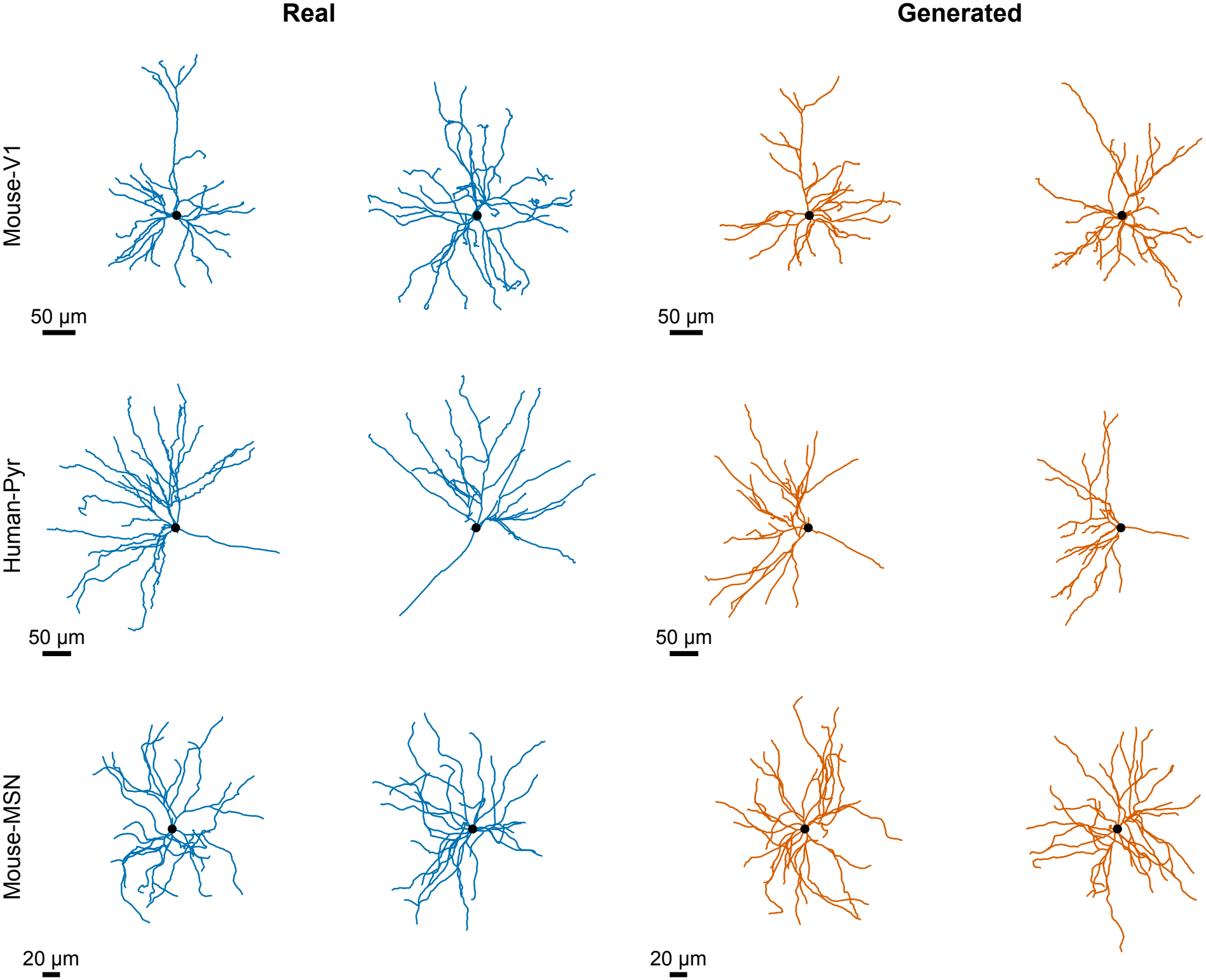
Representative Real (left, blue) and Generated (right, orange) neurons. Each row corresponds to one dataset and shows two Real and two Generated examples. Black nodes represent the soma. The two Real examples in Mouse-V1 are an excitatory pyramidal neuron (left) and a basket cell (right).

### 3.2 Morphometric Comparison

Figure 3 compares the distributions of the nine morphometrics (Section 2.7) for Real (test) and Generated neurons in Mouse-V1. For Number of branch points, Number of tips, Tortuosity, Max branch order, and Min branch angle, the distributions for the Generated neurons largely matched those for the Real neurons. This agrees with the observation in Section 3.1 that the representative Generated neurons in Mouse-V1 resembled the Real neurons in overall structure. For Number of stems and Total length, the distributions for Generated and Real neurons also generally agreed in shape, although they differed slightly in the tails. In contrast, the distribution of Max branch angle for the Generated neurons differed markedly in shape from that for Real neurons, with fewer Generated neurons having large maximum branch angles. For Mean branch angle, the shape of the distribution was reproduced, but the whole distribution was shifted toward smaller angles.

**Figure 3.**
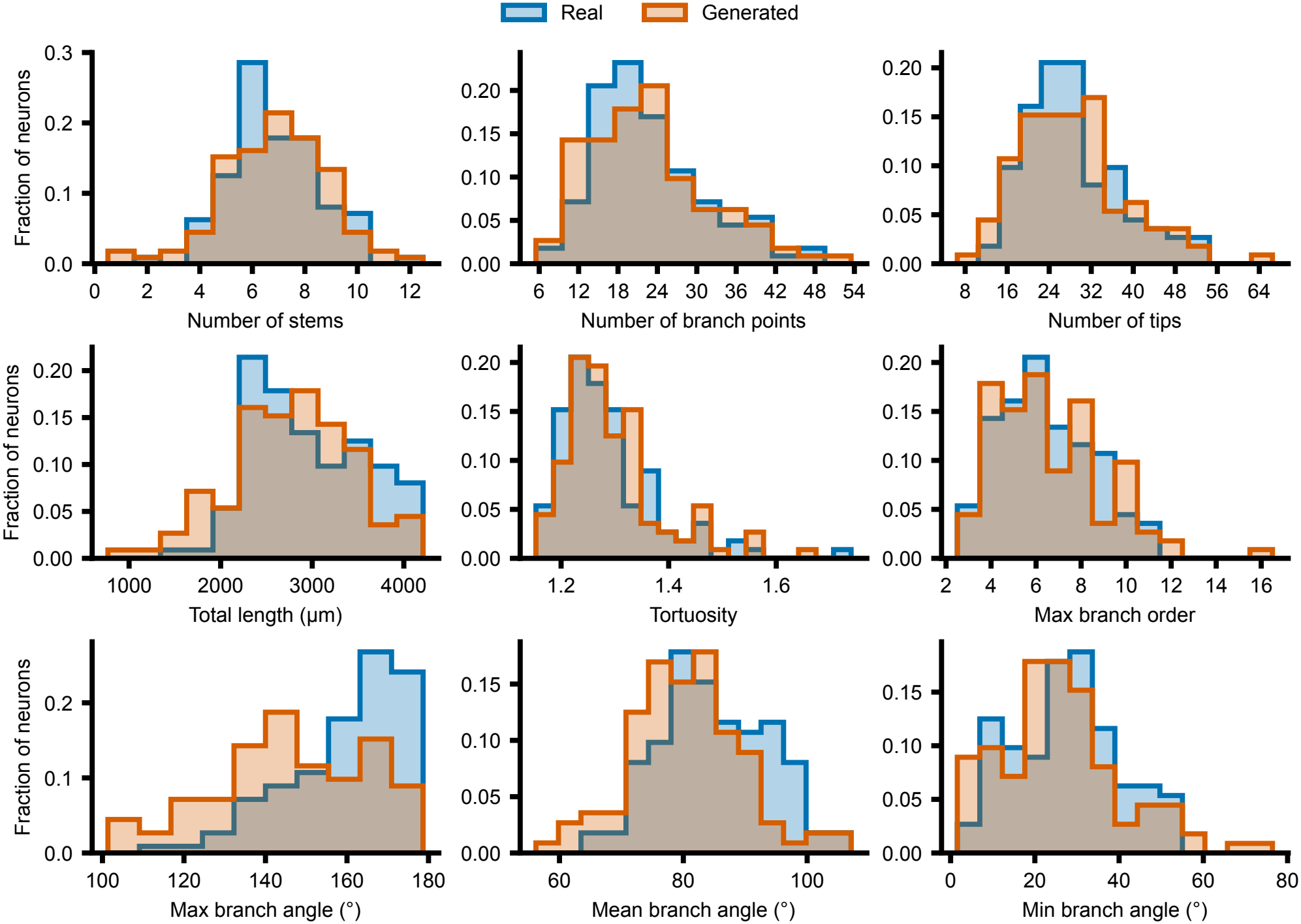
Distributions of the nine morphometrics for Real (test; blue) and Generated (orange) neurons in Mouse-V1. The y-axis represents the fraction of neurons. Each group contains *M*_test_ = 112 neurons.

Figure 4 compares the WD between the morphometric distributions of the Real and Generated neurons. For each metric, we judged the two distributions to be similar when the median of WD_gen_ fell within the 95% interval of WD_real_, that is, when the difference between them was comparable to the variability between samples of Real neurons.

**Figure 4.**
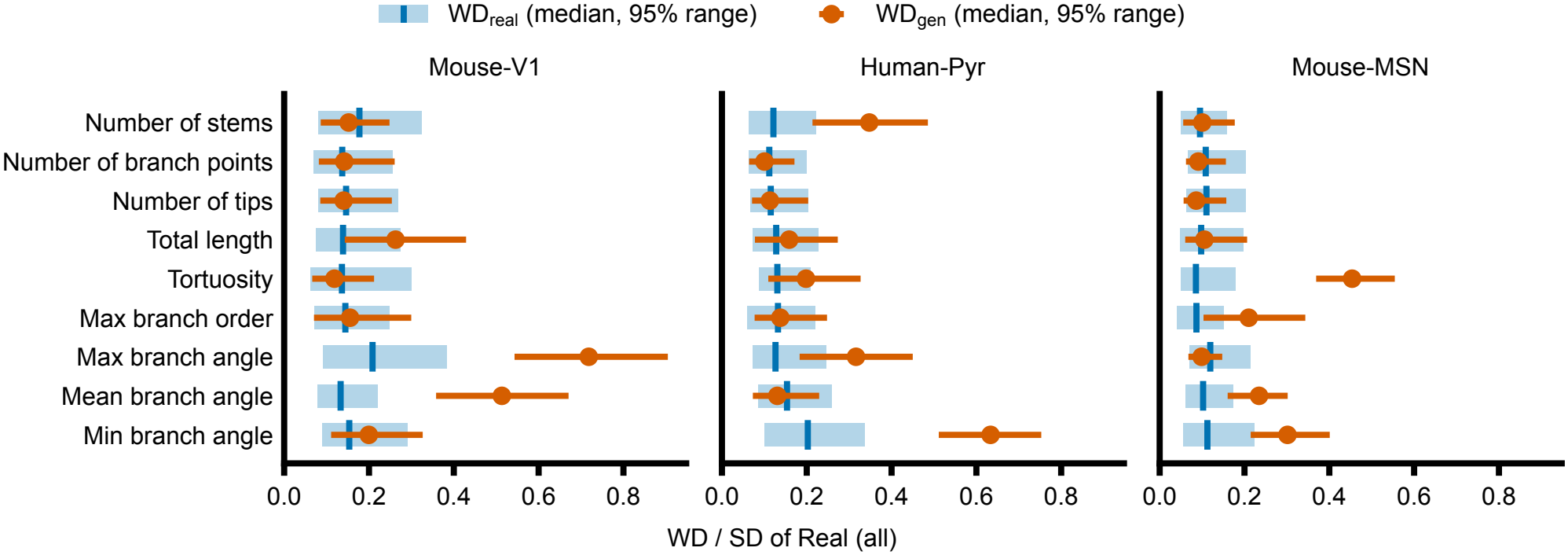
WD of morphometric distributions relative to Real (test) for Mouse-V1 (left), Human-Pyr (middle), and Mouse-MSN (right). Orange circles and lines represent the median and 95% interval (2.5–97.5 percentiles) of WD_gen_; blue vertical lines and bands represent the median and 95% interval of WD_real_. WD was normalized by the standard deviation of each metric in Real (all).

For all datasets, the medians of WD_gen_ for Number of branch points, Number of tips, and Total length fell within the 95% interval of WD_real_, indicating that the distributions of these metrics for the Generated neurons were similar to those for the Real neurons. In contrast, for two of the three branch angle metrics, the median of WD_gen_ fell outside the 95% interval of WD_real_ in every dataset, although which two metrics did so differed among datasets.

In Mouse-V1 (Figure 4, left), the medians of WD_gen_ also fell within the 95% interval of WD_real_ for Tortuosity and Max branch order, whose distributions generally agreed in Figure 3, indicating that these distributions were quantitatively similar. The same held for Number of stems and Total length, although their distributions differed slightly in the tails in Figure 3. This suggests that the differences in the tails were caused by a small number of neurons and were comparable to the sampling variability among Real neurons. In contrast, for Max branch angle and Mean branch angle, whose distributions differed in shape and location, respectively, the medians of WD_gen_ were larger than those for the other metrics and fell well outside the 95% interval of WD_real_, indicating that these distributions were not quantitatively similar. For Min branch angle, however, the median of WD_gen_ fell within the 95% interval of WD_real_. Together with the discrepancy in Max branch angle, this suggests that the model reproduced bifurcations with small angles but rarely generated those with large angles.

In Human-Pyr (Figure 4, middle), the distributions were similar for six metrics but not for Number of stems, Max branch angle, or Min branch angle. The discrepancy in Number of stems may be because the linear layer that predicts the number of children C (Figure 1C, bottom) did not sufficiently learn when to select the EOS class. EOS can be selected only when the parent of the next node would be the soma, that is, when C_*i*−1_ = 0 and the stack is empty; each time this occurs, the model chooses between starting a new stem and terminating generation. Thus, selecting EOS too early yields neurons with too few stems, whereas selecting it too late yields neurons with too many stems. For the branch angle metrics, the median of WD_gen_ fell within the 95% interval of WD_real_ for Mean branch angle but outside it for Max branch angle and Min branch angle. This suggests that, although the distribution of Mean branch angle was reproduced, branch angles varied more within individual Generated neurons than within Real neurons, with some bifurcations having very large or very small angles (Supplementary Figure S1).

In Mouse-MSN (Figure 4, right), the distributions were similar for five metrics but not for Tortuosity, Max branch order, Mean branch angle, or Min branch angle. Although the distributions of Number of branch points and Number of tips were reproduced, those of Max branch order and Tortuosity were not, suggesting that the model captured the numbers of bifurcations and terminal nodes but not the branch orders at which they occurred or the curvature of the dendrites (Supplementary Figure S2). In particular, some Real neurons had highly tortuous dendrites, and the model may not have generated such dendrites sufficiently, leading to the discrepancy in Tortuosity. In addition, the distributions of Mean branch angle and Min branch angle were shifted toward smaller angles, indicating that the model tended to generate bifurcations with small angles (Supplementary Figure S2).

## 4. Discussion

In this study, we proposed a generative model of neuronal morphology that learns the entire dendritic structure, including both nodes and edges. The model represents each neuron as a sequence of nodes in DF order and uses a Transformer to learn the distribution of the type and position of the next node given the preceding nodes. The models trained separately on the three datasets generated neuronal morphologies that reflected the characteristics of the Real neurons (Figure 2). The Generated morphologies largely reproduced the distributions of metrics related to branching structure and size, such as Number of branch points, Number of tips, and Total length (Figures 3, Supplementary Figure S1 and S2). More broadly, the WD-based evaluation showed that the Generated and Real distributions were similar for many metrics (Figure 4). However, in all datasets, the distributions of two of the three branch angle metrics were not reproduced. The Generated neurons tended to have smaller branch angles in Mouse-V1 and Mouse-MSN and a wider range of branch angles within each neuron in Human-Pyr.

### 4.1 Challenges in Reproducing Branch Angles

The branch angle distributions may not have been reproduced because the second children of bifurcations, which determine the branch angles, are difficult to learn. The branch angle depends on the direction of the second child of a bifurcation relative to the first, but in DF order the second child appears only after the entire subtree of the first child, which can be far from its parent and sibling in the sequence. Second children therefore differ from most other nodes, which immediately follow their parents. Because second children constitute only a small fraction of all nodes, they contribute little to the average loss. We weighted the loss term for these nodes by *λ* to mitigate this imbalance, but the branch angles were still not sufficiently reproduced.

### 4.2 Comparison with Existing Generative Approaches

Rule-based methods aim to generate biologically plausible morphologies by algorithmically emulating neuronal growth. Specifically, they grow all tips in parallel and use rules to decide whether each tip elongates, bifurcates, or terminates, and in which direction it elongates. For example, NeuroMaC (Torben-Nielsen and De Schutter, 2014) encodes the growth rules for each cell type as a program, in which the elongation direction and the bifurcation and termination probabilities are set by hand. Topological Neuron Synthesis (Kanari et al., 2022) derives the locations of bifurcations and terminations from metrics of real neurons, but still sets the elongation direction by hand. In both methods, the rules for each growth step are chosen a priori. Therefore, these methods cannot capture any other essential rules that were not chosen at the design stage.

Most previous learning-based methods learn only a few of the components that determine dendritic structure. These components include node positions, branching structure, and branch curvature. MorphGrower (Yang et al., 2024) generates only node positions, conditioned on the branching structure of a reference neuron. MorphoGen (Zhu et al., 2025) generates node positions as a point cloud and then estimates edges to connect them into a tree. Gupta et al. (2026) propose a method that jointly generates, for each tip node, whether it bifurcates or terminates and where it is placed; however, because the tree is reduced to its branch points and tips, the curvature of the branches between them cannot be learned.

Our results suggest that the proposed method can learn the morphological features specific to each dataset without redesigning rules for each cell type. Models with the same configuration, trained separately on the three datasets, generated neurons that reflected the characteristics of their respective datasets. This is because, instead of determining the type (terminal, continuation, or bifurcation) and position of each node according to predefined rules, the proposed method learns their distributions from data, conditioned on all previously generated nodes.

## AUTHOR CONTRIBUTIONS

IS: Conceptualization, Data curation, Formal analysis, Investigation, Methodology, Software, Validation, Visualization, Writing – original draft. TK: Funding acquisition, Resources, Supervision, Writing – review & editing.

## ACKNOWLEDGEMENTS

We thank Jun Nishii for invaluable advice. We also thank all members of BCL for their support.

## Supplementary Information

**Figure S1.**
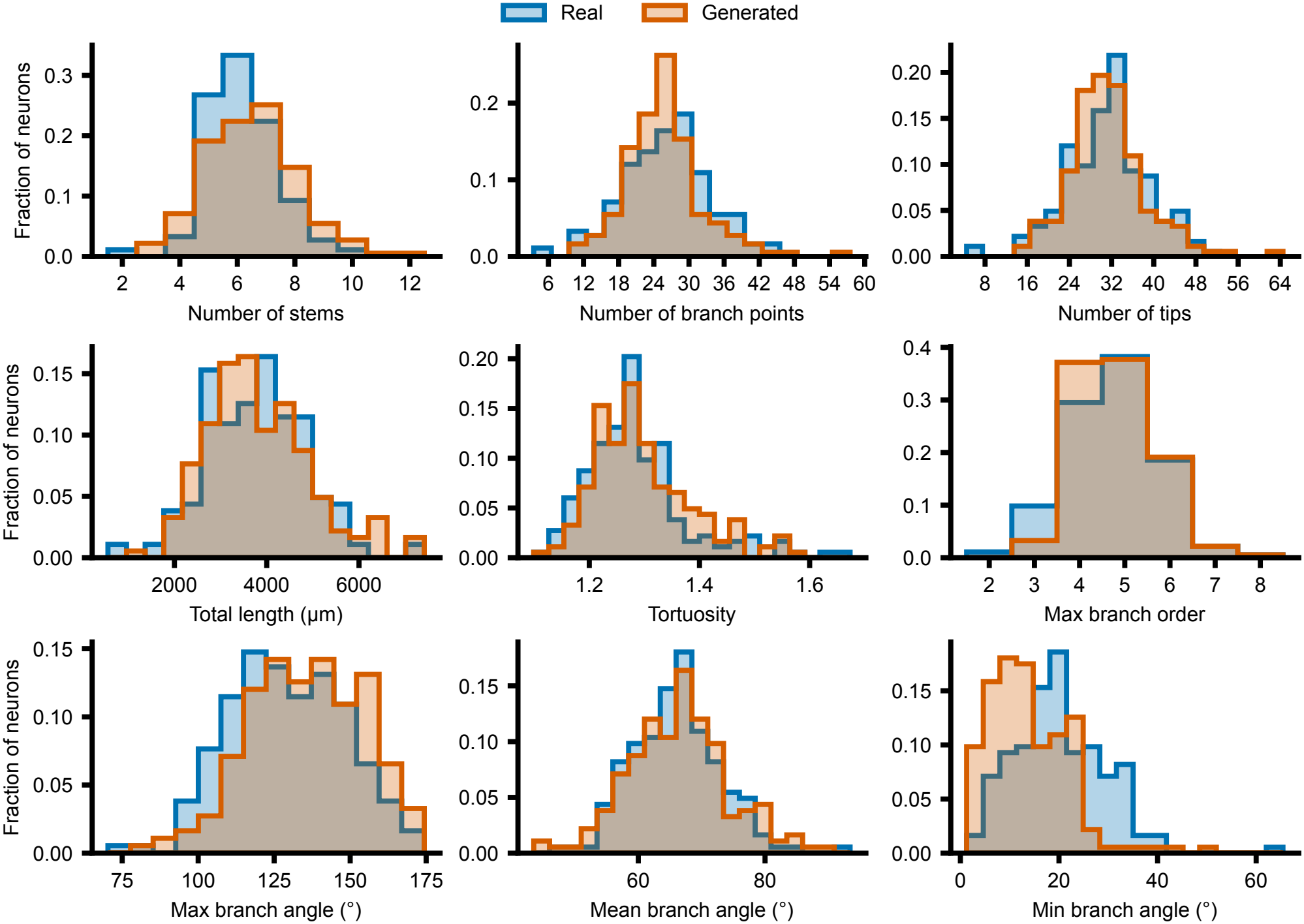
Distributions of the nine morphometrics for Real (test; blue) and Generated (orange) neurons in Human-Pyr. The y-axis represents the fraction of neurons. Each group contains *M*_test_ = 183 neurons.

**Figure S2.**
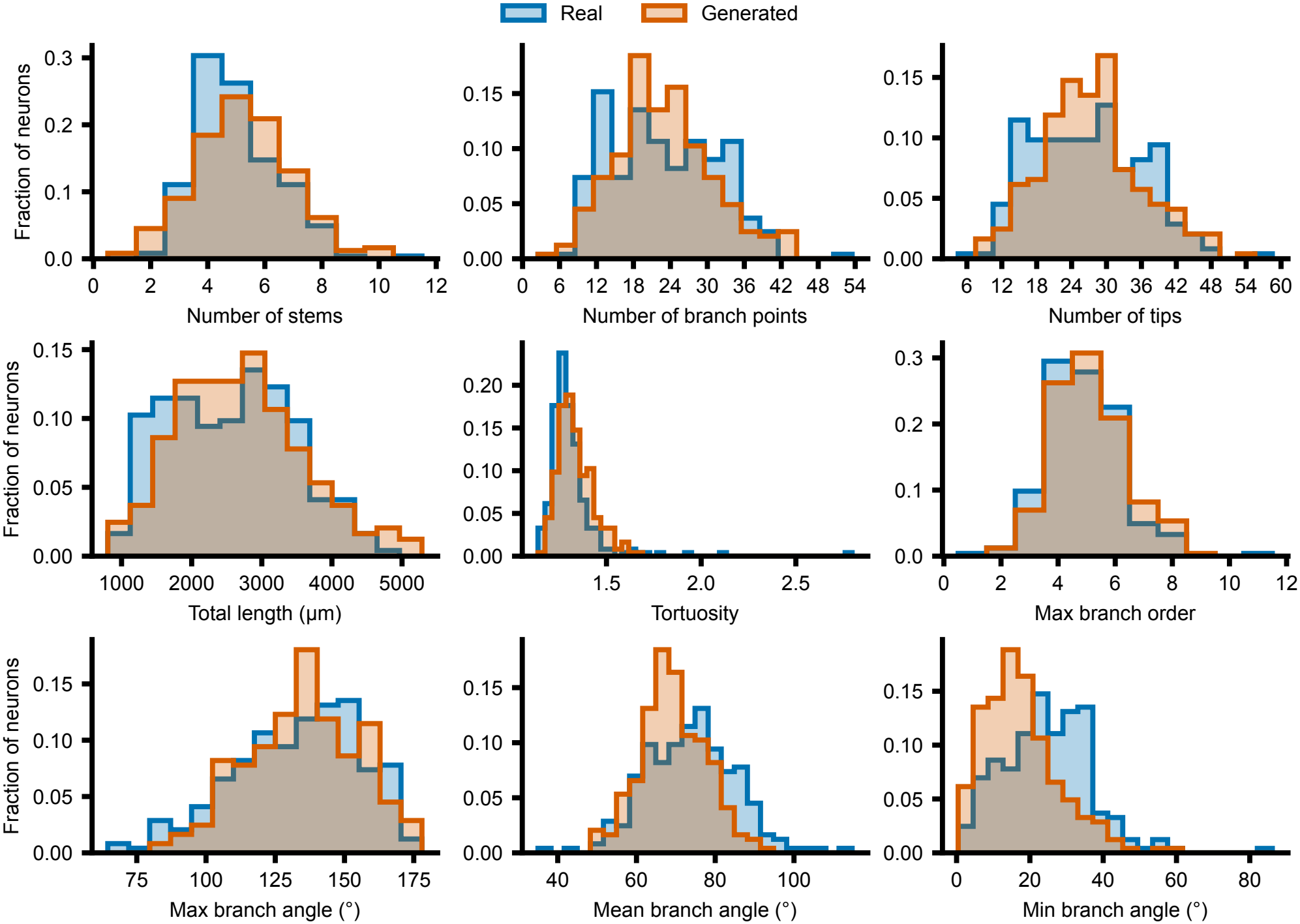
Distributions of the nine morphometrics for Real (test; blue) and Generated (orange) neurons in Mouse-MSN. The y-axis represents the fraction of neurons. Each group contains *M*_test_ = 244 neurons.

